# Emergence of G143A-associated QoI resistance in Stemphylium leaf blight pathogens of *Allium* crops

**DOI:** 10.64898/2026.12.20.775643

**Authors:** Donggyu Min, Soobin Shin, Soomin Lee, Jiyeun Park, Yeongyo Son, Juwon Yang, Jinhwan Oh, Loan Thi Tuyet Vang, Hosung Jeon, Nahyun Lee, Yugyeong Choi, Hyeon Ji Je, Yu Jin Jeong, Gyung Ja Choi, Hun Kim, Hokyoung Son

## Abstract

**BACKGROUND:** Stemphylium leaf blight (SLB) is a major disease affecting *Allium* crops, such as onion and garlic, worldwide. While fungicide-resistant isolates are being reported with increasing frequency, there is still a paucity of data regarding the fungicide sensitivity of SLB pathogens. Evaluating fungicide sensitivity is essential for developing effective disease management strategies. Furthermore, the resistance status of *Stemphylium* populations to respiration inhibitor fungicides, particularly QoI fungicides, remains poorly understood.

**RESULTS:** Two species, *Stemphylium eturmiunum* and *S. vesicarium*, were identified as the causal agents and pathogenicity assays showed that both species were capable of infecting onion seedlings. EC_50_-based fungicide sensitivity assays revealed a wide range of sensitivity to pyraclostrobin, a quinone outside inhibitor (QoI) fungicide. Notably, cross-resistance between QoI fungicides was observed in a subset of isolates. At the molecular level, we identified a conserved point mutation (G143A) associated with QoI resistance. Based on this conserved mutation, we developed a CAPS assay and a multiplex TaqMan assay as molecular diagnostic tools for detecting QoI-resistant isolates of both *S. eturmiunum* and *S. vesicarium*.

**CONCLUSION:** Overall, this study documents the nationwide emergence of QoI resistance in SLB pathogens of *Allium* crops in Korea and highlights the need for G143A-based resistance monitoring to guide fungicide management.

## 1 INTRODUCTION

Fungicides have been widely used for decades to control fungal diseases in both agricultural and medical fields. Most modern fungicides act by binding to specific target proteins in critical biological pathways, thereby disrupting key biochemical functions - a mechanism commonly referred to as the mode of action (MoA). Among them, respiration inhibitors are a broadly effective class of fungicides that includes quinone outside inhibitor (QoI) fungicides. QoIs inhibit the cytochrome bc_1_ complex, which is essential for electron transfer through complex III of the respiratory chain, by acting on the outer quinol (Qo) site of the complex.^1,2^ These fungicides exhibit broad-spectrum antifungal activity with high efficacy against a diverse range of plant-pathogenic fungi.^3^

However, prolonged application of fungicides with the same MoA can lead to the emergence of resistant fungal strains.^4^ Resistant isolates have been reported in field populations of various plant pathogenic fungi against several fungicides. QoI resistance is primarily associated with mutations in the target gene encoding cytochrome *b* (*cytb*), with amino acid substitutions such as F129L, G137R, and G143A identified in diverse plant-pathogenic fungi.^3,5^ Among these mutations, the G143A substitution is considered one of the most important and can result in loss of fungicide efficacy.^6,7^

Recently, Stemphylium leaf blight (SLB), caused by *Stemphylium vesicarium* and *S. eturmiunum*, has emerged as a major threat to garlic and onion production worldwide.^8–10^ *S. vesicarium* is the causal agent of SLB in various *Allium* crops as well as brown spot disease in pear.^11^ In addition to its broad host range, *S. vesicarium* can persist outside cultivated fields by overwintering on alternative hosts, including weeds, even after the removal of infected crops, which presents a substantial obstacle to effective disease management.^12^ In the case of *S. eturmiunum*, disease outbreaks have been increasingly documented in recent years.^8,13–15^ Leaves infected by both pathogens initially develop brown or purple lesions and water-soaked symptoms along the leaf blades, which later darken and are covered with abundant conidia.^9,16^ Premature senescence and drying of the foliage reduce photosynthetic capacity, ultimately leading to the inhibition of bulb development.^17^

Although the development of disease-resistant cultivars is considered the ideal approach for disease management, commercially available resistant cultivars for SLB have not yet been reported.^17^ Moreover, in garlic, conventional cross-breeding is challenging due to its predominantly vegetative propagation.^18^ Consequently, chemical control relying on fungicides with different MoA has been employed as the primary disease management strategy. However, intensive and continuous fungicide use has driven the emergence of fungicide-resistant *Stemphylium* species in diverse geographic regions.^19–21^ Despite these reports, information on fungicide resistance of *Stemphylium* species remains limited. Therefore, this study aimed to: (i) determine the species composition and virulence of SLB pathogens; (ii) evaluate their sensitivity to selected QoI fungicides; and (iii) identify target-site mutations and develop molecular diagnostic assays associated with QoI resistance. The findings are expected to provide comprehensive insights into disease occurrence, fungicide resistance, and the associated resistance mechanisms in SLB pathogens.

## 2 MATERIALS AND METHODS

### 2.1 Field sampling and fungal isolation

Diseased leaf samples exhibiting SLB symptoms were collected from garlic, onion, and Welsh onion fields across seven provinces in Korea between 2024 and 2025. Leaf tissues were excised from lesion margins, surface-sterilized with 1% NaClO for 1 min, and rinsed three times with sterile deionized water. The sterilized tissues were placed on PDA plates supplemented with 100 µg/mL ampicillin and streptomycin, then incubated at 25 ℃ in darkness. On the fifth day of incubation, small mycelial plugs were excised from the colony margins and transferred to fresh PDA plates for purification. Purified isolates were preserved in 20% glycerol at –80 ℃ for further use. Isolates used in this study are listed in Supplemental Table S1.

### 2.2 Fungal identification

Genomic DNA of each isolate was extracted from fungal mycelia cultured on PDA using the quick and safe fungal DNA extraction method as previously described.^22^ Conventional PCR assays were performed to amplify the internal transcribed spacer (ITS) region of the rDNA and the glyceraldehyde 3-phosphate dehydrogenase (*gpd*) gene. The PCR amplification was performed with primers ITS5/ITS4 and gpd1/gpd2 (Supplemental Table S2). PCR reactions were prepared using AccuPower PCR Premix (Bioneer, Daejeon, Republic of Korea). The amplification program consisted of an initial denaturation at 95 ℃ for 5 min, followed by 35 cycles of denaturation at 94 ℃ for 30 s, annealing at 58 ℃ for 30 s, and extension at 72 ℃ for 1 min, with a final extension at 72 ℃ for 5 min. PCR products were purified and sequenced bidirectionally by a commercial sequencing service (Macrogen, Seoul, Republic of Korea). Forward and reverse sequences were assembled and aligned using SeqMan software (DNASTAR Inc., Madison, USA) to generate consensus sequences. Preliminary identification was conducted by comparing ITS rDNA sequences with reference sequences available in the GenBank database using BLASTn. Subsequent analyses focused on sequences showing high similarity to members of the genus *Stemphylium* based on BLAST results.

For phylogenetic analysis, DNA sequences were aligned using MEGA version 12.0.^23^ Phylogenetic relationships were inferred using the maximum likelihood method implemented in RAxML based on the general-time-reversible model with invariant sites and gamma distribution (GTR+I+G) and 1,000 bootstrap replicates.^24^ The sequence data generated in this study were deposited in the NCBI GenBank database under the following accession numbers: for *S. eturmiunum*, ITS (PZ177035 ∼ PZ177140) and *gpd* (PZ190980 ∼ PZ191085); and for *S. vesicarium*, ITS (PZ176983 ∼ PZ177032) and *gpd* (PZ190930 ∼ PZ190979).

### 2.3 Assessment of fungicide sensitivity

The sensitivity of the isolates to fungicides was evaluated using a mycelial growth inhibition assay on fungicide-amended media. Pyraclostrobin (Sigma-Aldrich, St. Louis, Mo, USA) was selected as a representative QoI fungicide. This fungicide was dissolved in dimethyl sulfoxide (DMSO) and incorporated into the media to achieve final fungicide concentrations of 0, 0.005, 0.05, 0.5, 5, 50 and 250 µg/mL. Plates containing the fungicide were supplemented with 100 µg/mL salicylhydroxamic acid (SHAM; Sigma-Aldrich) to inhibit alternative oxidase (AOX) respiration. An equivalent volume of solvent was added to the control plates. Each isolate was cultured on PDA plates for 7 days in the dark at 25 ± 1 ℃. A 5-mm-diameter mycelial plug was taken from the margin of colonies and placed upside down at the center of each plate. After incubation for 5 days under the same conditions, colony diameters were measured along two perpendicular directions.

Mycelial growth inhibition was calculated as:

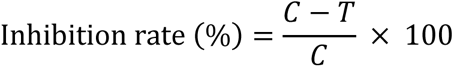

where *C* is the mean colony diameter of the untreated control and *T* is the colony diameter of the treated samples. The inhibition rates at each concentration were used to construct dose–response curves. Dose–response relationships were analyzed using the ‘drc’ package in R (version 4.3.2). A three-parameter log-logistic model (LL.3) was fitted to the data, and half maximal effect concentrations (EC_50_) were estimated based on the fitted model parameters.

### 2.4 Virulence and disease control efficacy assay

Virulence of the *Stemphylium* isolates was evaluated using four-leaf-stage *Allium cepa* L. (cv. Redoneball 1115) plants grown in a greenhouse for approximately 100 days after sowing. The leaf surface was gently wounded by rubbing with sterile cotton wool before inoculation. Conidial suspensions of *Stemphylium* spp. were prepared as described previously,^25^ adjusted to 3 × 10^5^ conidia/mL, and sprayed uniformly onto the leaves until runoff. After inoculation, the seedlings were maintained under high-humidity conditions for 48 h and then incubated in a growth chamber at 25°C with a 12-h light/12-h dark photoperiod and 80% relative humidity. Disease severity was assessed 7 days after inoculation (dpi) using the first, second, and third leaves of each seedling and expressed as the percentage of diseased leaf area relative to the total leaf area.

For the disease control efficacy assay, five QoI fungicides were dissolved in DMSO and sprayed onto leaves at 1 and 10 μg/mL 24 h before inoculation. Control plants were treated with an equal volume of 1% DMSO. Pathogen inoculation and post-inoculation incubation were performed as described above. Disease control efficacy was determined by comparing disease severity in fungicide-treated plants with that in DMSO-treated control plants. Each treatment consisted of three biological replicates.^26^

### 2.5 Cross-resistance of QoI fungicides

Cross-resistance was assessed using isolates classified as resistant or sensitive based on their EC_50_ values. Five QoI fungicides - pyraclostrobin, azoxystrobin (Sigma-Aldrich), metominostrobin (Sigma-Aldrich), kresoxim-methyl (Sigma-Aldrich), and trifloxystrobin (Sigma-Aldrich) - were selected for the study. Fungicide concentrations were set at 0, 0.005, 0.05, 0.5, 5, and 50 µg/mL. For QoI fungicide treatments, SHAM was added to all concentrations at a final concentration of 100 µg/mL. The inoculation and measurement were carried out using the same procedure described above. Spearman’s correlation test was performed to assess cross-resistance. EC_50_ values exceeding 50 µg/mL were treated as 51 µg/mL for the purpose of Spearman’s rank correlation analysis.

### 2.6 Detection of G143A mutation of *cytb* by cleaved amplified polymorphic sequence (CAPS) assay

The presence of the G143A mutation was determined using a PCR-based method previously described.^27,28^ PCR amplification of a portion of the *cytb* gene was performed for 50 *S. vesicarium* and 106 *S. eturmiunum* isolates using the primer pair Cytb-F/R. The resulting PCR amplicons were subjected to cleaved amplified polymorphic sequence (CAPS) analysis using *Fnu*4HI (isoschizomer *Sat*I; NEB, Ipswich, MA, USA). PCR products were digested at 37 ℃ for 2 h according to the manufacturer’s instructions. The digested fragments were separated by electrophoresis on a 2% agarose gel. The sequence data generated in this study were deposited in the NCBI GenBank database under the following accession numbers: for *S. eturmiunum*, *cytb* (PZ191136 – PZ191239); and for *S. vesicarium*, *cytb* (PZ191086 – PZ191135).

### 2.7 TaqMan probe design and optimization for the detection of the G143A mutation

To detect the presence of the G143A mutation in *S. vesicarium* and *S. eturmiunum* isolates, a real-time PCR assay targeting a 110 bp fragment was developed based on a previously reported TaqMan assay for the detection of the G143A mutation in *Botrytis cinerea*, using two primers (Cytb-TAQ-F and Cytb-TAQ-R) and two TaqMan probes (RESI- and SENSI-probe) (Supplemental Table S2).^27^ The RESI- and SENSI-probes were labeled at the 5′ end with 6-carboxyfluorescein (FAM) and cyanine 5 (Cy5), respectively, and at the 3′ end with black hole quencher series (BHQ1 and BHQ2). These fluorophores enabled multiplex discrimination between mutant and wild-type alleles. To enhance assay specificity and improve detection of the single nucleotide polymorphism, each probe incorporated a modified locked nucleic acid (LNA) at the mutation site. The probes were designed with melting temperatures approximately 10 ℃ higher (61.1 and 60.8 °C) than those of the primers (50 ℃).

Multiplex TaqMan PCR was conducted using TOPreal™ Probe qPCR PreMIX (Enzynomics, Daejeon, Republic of Korea) following the manufacturer’s instructions. A total of 5 ng of DNA template was used per reaction, and water was included as a negative control in place of the DNA template. The cycling conditions consisted of an initial denaturation at 95 ℃ for 10 min, followed by 45 cycles of 95 ℃ for 10 s and 60 ℃ for 30 s. Primers and LNA-modified TaqMan probes were synthesized by Bioneer (Daejeon, Republic of Korea). The assay was performed and analyzed using a CFX96 real-time PCR detection system (Bio-Rad Laboratories, Hercules, CA, USA).

Standard curves were prepared from serial dilutions of DNA obtained from *S. eturmiunum* and *S. vesicarium* isolates with or without the G143A genotype. DNA concentrations were 5, 1, 0.5, 0.1, 0.05, and 0.005 ng. Reactions were performed in triplicate with water serving as the negative control. For each genotype, standard curves were generated from the dilution series using GraphPad Prism 8 (GraphPad Software, San Diego, CA, USA). The amplification efficiencies were calculated as follows:

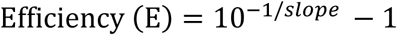

## 3 RESULTS

### 3.1 Identification of Stemphylium leaf blight associated fungi in the Republic of Korea

To survey the species composition of Stemphylium leaf blight (SLB) pathogens in Korea, fungal isolates were obtained from *Allium* leaves exhibiting blight symptoms collected across seven provinces between 2024 and 2025 (Fig. 1(A)). Based on the ITS phylogeny, 156 isolates representing *Stemphylium* were selected for multi-locus phylogenetic analysis, and partial *gpd* gene sequences were generated and combined with the existing ITS sequence data. The final dataset comprised 156 *Stemphylium* isolates, closely related taxa represented by isolates used in previous taxonomic studies, and the outgroup isolate GV14-631-a1, an *Alternaria alternata*.^29,30^ Phylogenetic analysis of concatenated ITS and *gpd* sequences clearly separated the isolates into 106 *S. eturmiunum* isolates and 50 *S. vesicarium* isolates (Fig. 1(B)). Because of the large number of isolates, the tree was collapsed to facilitate visualization. The representative isolates for the collapsed *S. vesicarium* clades were CBS 715.68, CBS 311.92, CBS 123005, CBS 133474, CBS 133914, CBS 124279, and CBS 322.49, whereas those for *S. eturmiunum* were CBS 109845, CBS 122124, CBS 668.80, CBS 122641, and CBS 124652.

**Figure 1.**
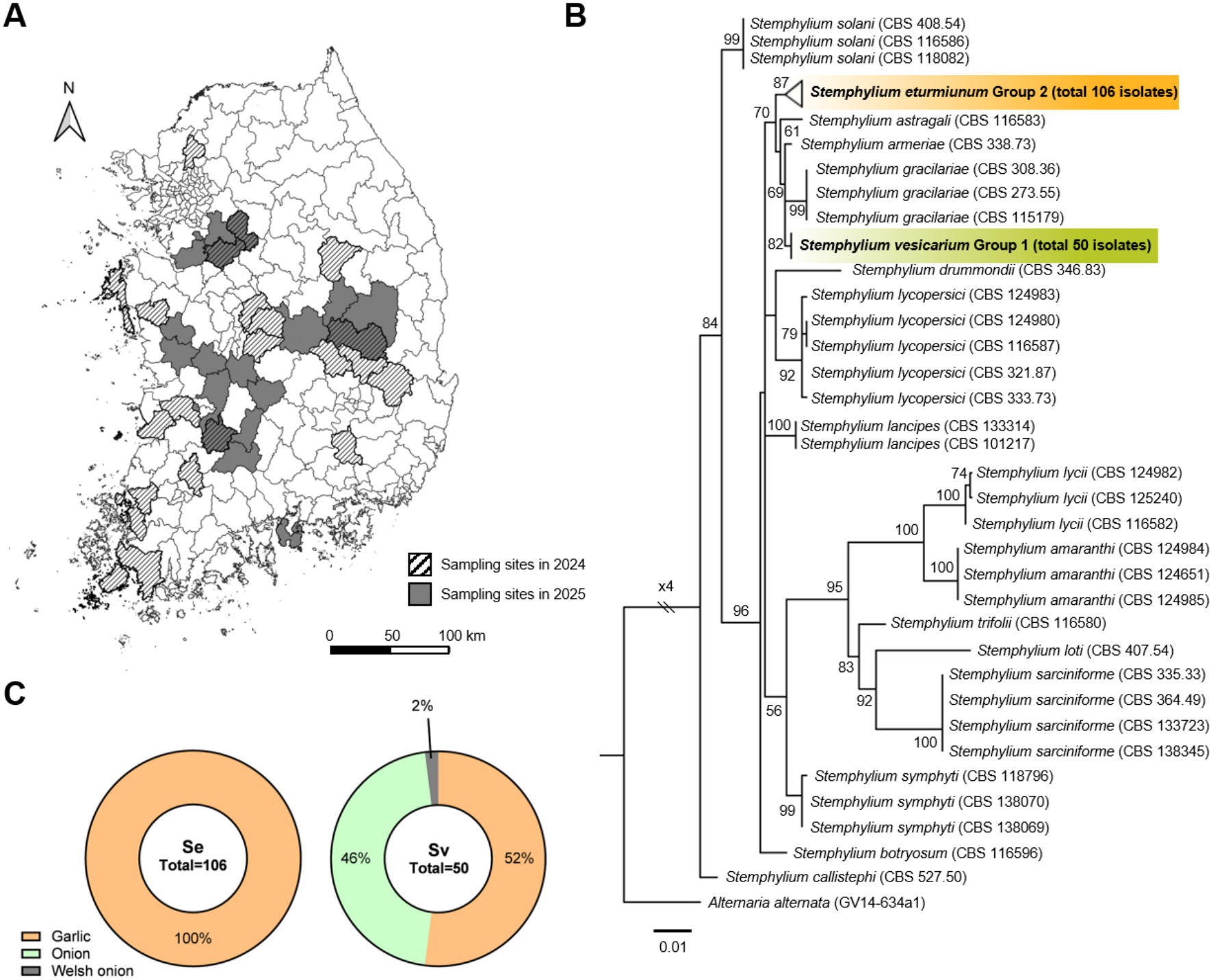
Identification of Stemphylium leaf blight (SLB) pathogens. **(A)** Map showing the distribution of sampling locations during 2024 (diagonal pattern) and 2025 (gray) in the *Allium* crops-growing region of Korea. **(B)** Maximum likelihood (ML) phylogeny of *Stemphylium* spp. associated with SLB based on ITS and *gpd* combined sequences. Bootstrap values (>50%) from 1,000 replicates were included at the nodes. **(C)** Ratio of isolation host types of *S. eturmiunum* and *S. vesicarium*.

Interestingly, *S. vesicarium* isolates were obtained from garlic (52%), onion (46%), and Welsh onion (2%) leaves, whereas *S. eturmiunum* was detected exclusively in garlic leaves (Fig. 1(C)). These findings suggest that SLB in Korean *Allium* crops is primarily associated with *S. eturmiunum* and *S. vesicarium*, which showed distinct host-origin patterns.

### 3.2 Variation in pyraclostrobin sensitivity among *Stemphylium* isolates

We assessed the sensitivity of these *Stemphylium* pathogens to the QoI fungicide pyraclostrobin, which was selected based on its reported high efficacy.^12,31^ The fungicide sensitivity of the isolates was assessed using a mycelial growth inhibition assay. The half-maximal effective concentration (EC_50_) was determined for each isolate based on mycelial growth inhibition rates at seven fungicide concentrations, enabling assessment of fungicide sensitivity for *S. eturmiunum* and *S. vesicarium* (Fig. 2(A); Table 1). For descriptive purposes, isolates were operationally categorized by their EC₅₀ values as follows: sensitive, 0 ≤ EC_50_ < 1 µg/mL; low resistance, 1 ≤ EC_50_ < 10 µg/mL; moderate resistance, 10 ≤ EC_50_ < 50 µg/mL; and high resistance, EC_50_ ≥ 50 µg/mL.

**Figure 2.**
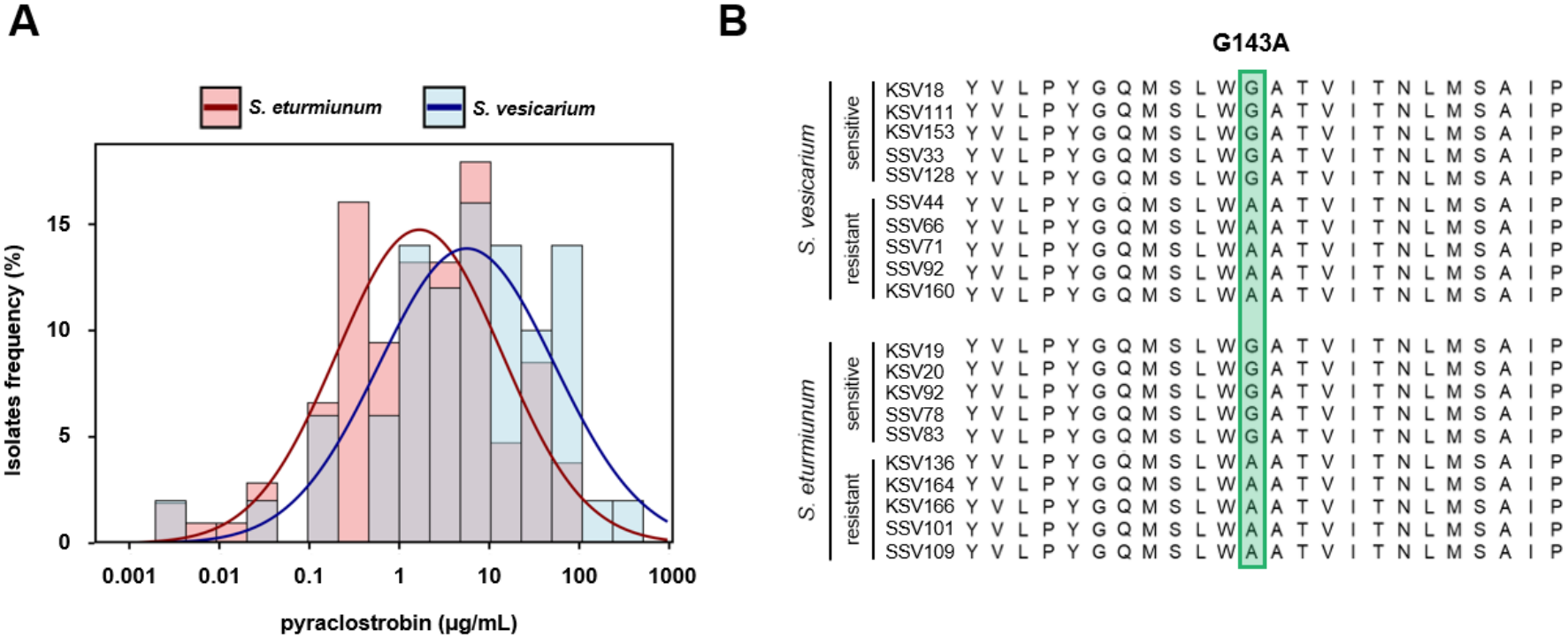
*In vitro* sensitivity of Stemphylium leaf blight (SLB) pathogens to pyraclostrobin. **(A)** Frequency distributions of EC_50_ values for *S. eturmiunum* (n = 106) and *S. vesicarium* (*n* = 50) in response to pyraclostrobin. Blue bars and lines represent *S. vesicarium*, while red bars and lines indicate *S. eturmiunum*. **(B)** Amino acid sequence alignment of cytochrome *b* in SLB pathogens showing variation at position 143. The green rectangle indicates the G143A mutation site.

**Table 1.** EC_50_ values of *Stemphylium* isolates for pyraclostrobin.

| **Fungicide** | **Average EC<sub>50</sub> value (µg/mL)** |  | **Lowest EC<sub>50</sub> value (µg/mL)** |  | **Highest EC<sub>50</sub> value (µg/mL)** |  |
|  | **Se<sup>a</sup>** | **Sv<sup>b</sup>** | **Se** | **Sv** | **Se** | **Sv** |
|---|---|---|---|---|---|---|
| Pyraclostrobin | 7.807 ± 13.989 | 25.846 ± 50.413 | 0.003 | 0.003 | 66.924 | 311.173 |

<sup>a</sup> Se = *Stemphylium eturmiunum*
<sup>b</sup> Sv = *Stemphylium vesicarium*

EC50 values ranged widely in both species, from 0.003 to 66.924 µg/mL in *S. eturmiunum* and from 0.003 to 311.173 µg/mL in *S. vesicarium*. The isolates consequently displayed diverse responses to this fungicide, ranging from sensitive to highly resistant (Fig. 2(A)).

### 3.3 QoI-resistant *Stemphylium* isolates highlighting conserved point mutation at the target site

Considering that the G143A mutation in the *cytb* gene has been widely reported as a major mechanism of QoI resistance in numerous fungal species, we examined the molecular basis of pyraclostrobin resistance by analyzing the *cytb* gene, which encodes the target protein of QoI fungicides. Notably, the G143A mutation was detected in pyraclostrobin-resistant isolates (Fig. 2(B)). The G143A mutation results in an amino acid change from glycine to alanine (GGT to GCT) at codon 143. A 757 bp fragment of *cytb* was successfully amplified, and the G143A mutation was detected in a total of 96 isolates, comprising 55 *S. eturmiunum* isolates and 41 *S. vesicarium* isolates. These results indicate that QoI resistance was detected in field populations of both pathogens causing Stemphylium leaf blight and was strongly associated with the G143A mutation.

### 3.4 Cross-resistance between QoI fungicides

To investigate whether the resistance detected in resistant isolates was maintained against other fungicides with the same MoA, cross-resistance among these fungicides was examined. Based on EC_50_ values, representative isolates were selected from both resistant and sensitive groups, with two sensitive and two resistant isolates from each species used for the cross-resistance assay against fungicides with similar modes of action (Table 2).

**Table 2.** EC_50_ values of selected isolates for cross-resistance analysis.

| **Isolate** | **Species<sup>a</sup>** | **EC<sub>50</sub> (μg/mL)** |  |  |  |  |
|  |  | **Pyraclostrobin** | **Azoxystrobin** | **Kresoxim-methyl** | **Metominostrobin** | **Trifloxystrobin** |
|---|---|---|---|---|---|---|
| KSV18 | Sv | 0.178 | 1.742 | 2.160 | 10.213 | 2.571 |
| KSV111 | Sv | 0.011 | 0.110 | 0.079 | 2.732 | 0.090 |
| KSV19 | Se | 0.107 | 3.164 | 1.409 | 5.470 | 5.297 |
| KSV107 | Se | 0.097 | 0.118 | 1.051 | 9.696 | 0.077 |
| KSV160 | Sv | >50 | >50 | >50 | >50 | >50 |
| SSV71 | Sv | >50 | >50 | >50 | >50 | >50 |
| KSV164 | Se | 22.496 | >50 | >50 | >50 | >50 |
| SSV109 | Se | 7.714 | >50 | >50 | >50 | >50 |

<sup>a</sup> Se and Sv represent *S. eturmiunum* and *S. vesicarium*, respectively.

At 5 µg/mL pyraclostrobin, sensitive isolates showed lower relative growth (32.4%, 14.9%, 18.0%, and 31.3%), whereas resistant isolates exhibited higher relative growth (74.2%, 81.1%, 48.6%, and 55.4%). Similar trends were observed for the other four QoI fungicides (Fig. 3(A)). Spearman’s rank correlation analysis revealed positive cross-resistance between pyraclostrobin and azoxystrobin (ρ = 0.9187, *p* = 0.0013), as well as between pyraclostrobin and kresoxim-methyl (ρ = 0.9442, *p* = 0.0004), metominostrobin (ρ = 0.9187, *p* = 0.0013), and trifloxystrobin (ρ = 0.8932, *p* = 0.0028) (Fig. 3(B)). Similar cross-resistance patterns were observed in *S. eturmiunum* and *S. vesicarium*, with no apparent differences between the two species. These results suggest broad cross-resistance among the tested QoI fungicides in representative resistant isolates.

**Figure 3.**
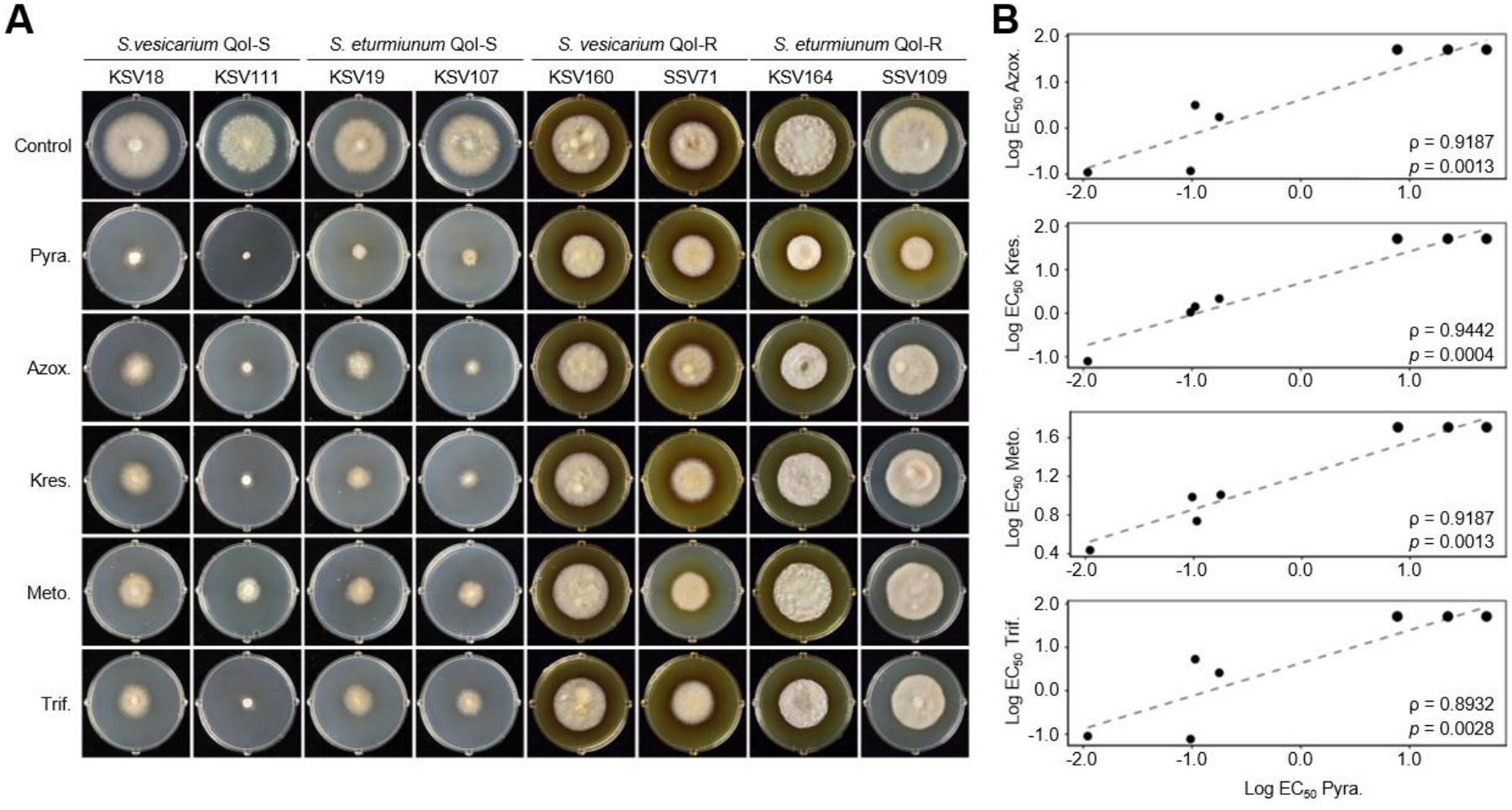
Cross-resistance test of isolates selected for each fungicide. **(A)** Mycelial growth of representative sensitive and resistant isolates on potato dextrose agar (PDA) amended with QoI fungicides (5 µg/mL) after 5 days of incubation. **(B)** Spearman correlation analysis was performed to assess cross-resistance among different fungicides using log-transformed EC_50_ values (logEC_50_) for selected isolates treated with QoI fungicides. Each dot represents an individual isolate. ρ denotes Spearman’s correlation coefficient, and *P* < 0.05 indicates statistical significance. Abbreviations: Azox., azoxystrobin; Kres., kresoxim-methyl; Meto., metominostrobin; Trif., trifloxystrobin; and Pyra., pyraclostrobin.

### 3.5 Virulence assessment and QoI fungicide efficacy of SLB pathogens

Based on the isolation frequencies, *S. eturmiunum* was isolated exclusively from garlic, whereas *S. vesicarium* was recovered from a wide range of *Allium* crops (Fig. 1(C)). However, previous studies have reported that *S. eturmiunum* possesses a broad host range.^8,13–15,32^ To determine whether both species are pathogenic to onion, pathogenicity assays were conducted on onion seedlings (Fig. 4). Both *S. eturmiunum* and *S. vesicarium* successfully infected onion seedlings, demonstrating that both species are pathogenic on this host. Both *S. vesicarium* and *S. eturmiunum* isolates caused high levels of disease severity on onion seedlings, with disease severity ranging from 54.2% to 91.7% for *S. vesicarium* and from 73.3% to 100% for *S. eturmiunum*. Overall, *S. eturmiunum* isolates tended to cause higher disease severity than *S. vesicarium* isolates, although the severity levels largely overlapped between the two species.

**Figure 4.**
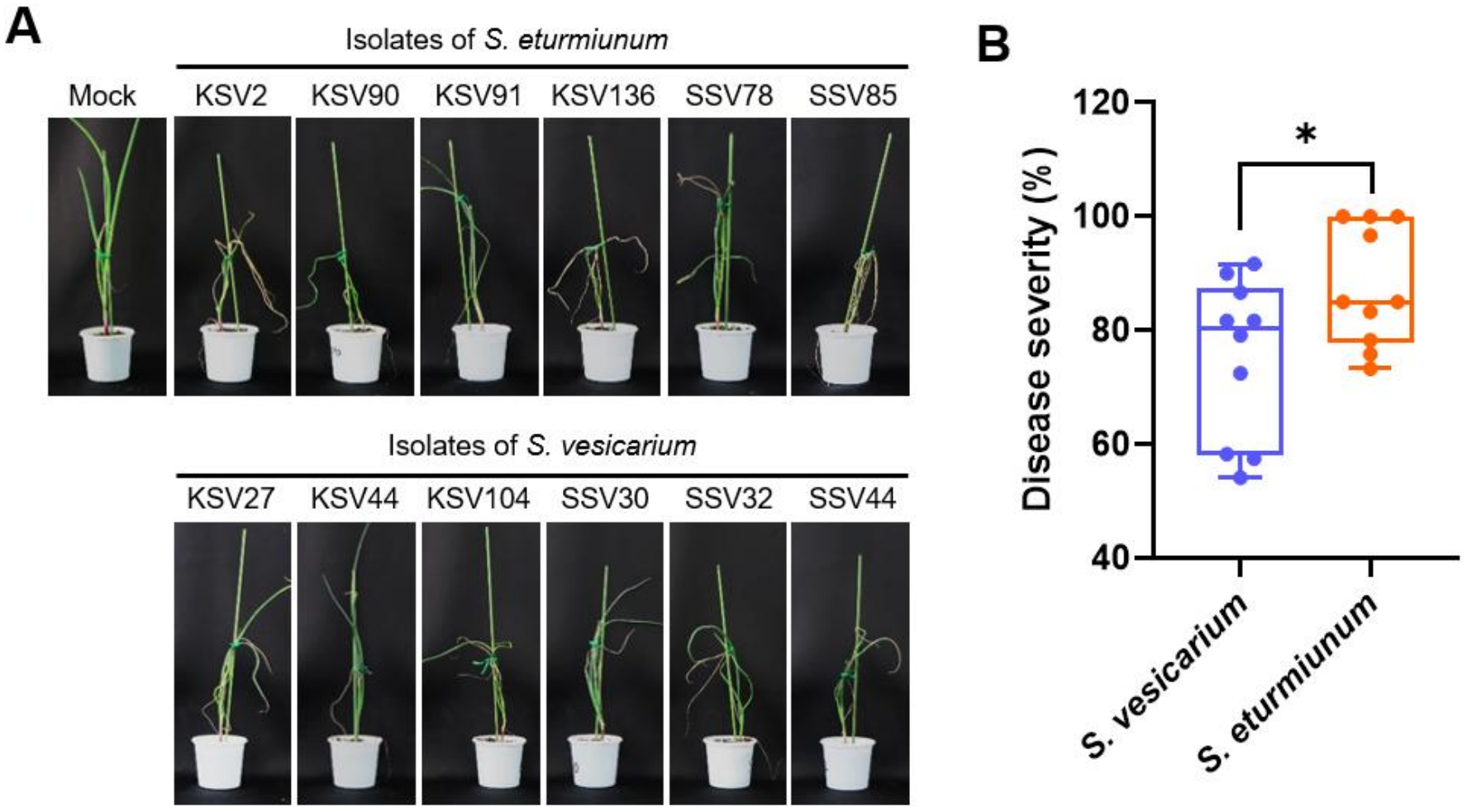
Virulence of Stemphylium leaf blight (SLB) pathogens on onion seedlings. **(A)** Representative photographs of onion seedlings inoculated with *S. eturmiunum* and *S. vesicarium*. Ten representative isolates from each species were selected for pathogenicity assays. Onion seedlings were inoculated with conidial suspensions of each isolate, and disease severity was recorded at 7 days post-inoculation (dpi). **(B)** Box plots showing the disease severity caused by *S. eturmiunum* (red) and *S. vesicarium* (blue) on onion seedlings at 7 dpi. An asterisk indicates significant difference between *S. eturmiunum* and *S. vesicarium* (Student’s t-test, *p* < 0.05).

Based on the *in vitro* fungicide resistance observed in selected isolates, we further evaluated fungicide efficacy *in vivo* on onion seedlings (Fig. 5) using isolates carrying either the G143A mutation or the wild-type G143 allele in the *cytb* gene. Except for pyraclostrobin and metominostrobin, no significant differences in disease control were observed between G143A and G143 isolates. However, isolates harboring the G143A mutation displayed considerable variation in their responses to QoI fungicides. Furthermore, some resistant isolates occasionally produced more severe disease symptoms on fungicide-treated onion seedlings than on 1% DMSO-treated control seedlings (Supporting information, Fig. S1). In particular, SSV71, which was confirmed to carry the G143A mutation, showed high disease control values for all QoI fungicides except pyraclostrobin. Another resistant isolate, KSV160, showed a similar pattern for metominostrobin, kresoxim-methyl, and trifloxystrobin. In contrast, the other two resistant isolates, KSV164 and SSV109, showed low fungicide efficacy for all five selected QoI fungicides. These results suggest that, although the G143A mutation is strongly associated with QoI resistance, the magnitude of disease control can vary among isolates, possibly due to additional intrinsic factors affecting fungicide response in planta.

**Figure 5.**
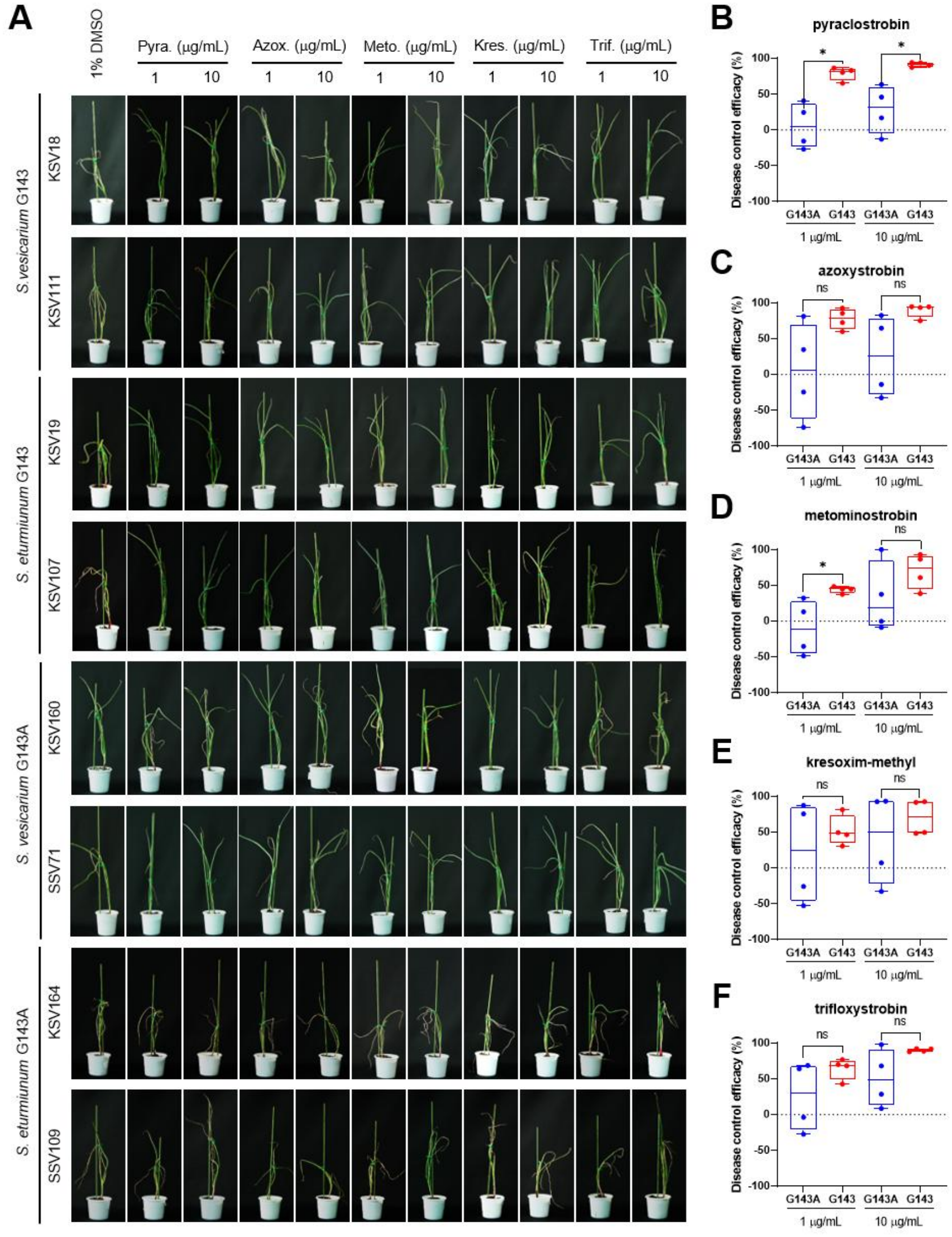
Efficacy of QoI fungicides against G143 and G143A isolates on onion seedlings. **(A)** Representative photographs of onion seedlings treated with five QoI fungicides (pyraclostrobin, azoxystrobin, metominostrobin, kresoxim-methyl, and trifloxystrobin) and inoculated with G143 or G143A genotype isolates. Four isolates from each genotype were selected for the assay. Onion seedlings were inoculated with conidial suspensions of each isolate, and disease severity was assessed at 7 days post-inoculation (dpi). **(B-F)** Box plots showing the disease control values of G143A and G143 isolates. Disease control efficacy was determined by comparing disease severity in fungicide-treated plants with that in DMSO-treated control plants for each QoI fungicide [**(B)** pyraclostrobin, **(C)** azoxystrobin, **(D)** metominostrobin, **(E)** kresoxim-methyl, and **(F)** trifloxystrobin] at concentrations of 1 and 10 μg/mL following inoculation with the same isolate. Negative values indicate that disease severity was greater on fungicide-treated plants than on control plants. An asterisk indicates a significant difference between G143 and G143A isolates within each fungicide treatment (Mann-Whitney test, *p* < 0.05; ns, not significant). Abbreviations: Azox., azoxystrobin; Kres., kresoxim-methyl; Meto., metominostrobin; Trif., trifloxystrobin; and Pyra., pyraclostrobin.

Overall, these results indicate that both *S. eturmiunum* and *S. vesicarium* are capable of infecting onion seedlings, although *S. eturmiunum*, despite being isolated exclusively from garlic in this study, exhibited greater virulence on onion. Furthermore, the G143A mutation was associated with reduced efficacy of QoI fungicides, although the magnitude of resistance varied among isolates.

### 3.6 Detection of the G143A mutation by CAPS and multiplex TaqMan assay

To rapidly determine the resistance status of field isolates, we performed cleaved amplified polymorphic sequence (CAPS) and TaqMan assays. For these analyses, isolates were randomly selected from both resistant and sensitive populations. PCR amplicons of a 757 bp fragment of the *cytb* gene were digested with the restriction enzyme *Fnu*4HI, which recognizes the 5′-GC/NGC-3′ sequence. In isolates carrying the G143A mutation, digestion produced a three-band pattern consisting of 143, 251, and 363 bp fragments (Fig. 6(A)). In contrast, pyraclostrobin-sensitive isolates showed digestion at a single site, generating two fragments of 363 and 394 bp; however, due to the small size difference between these fragments, they appeared as a single band on agarose gel electrophoresis (Fig. 6(B)).

**Figure 6.**
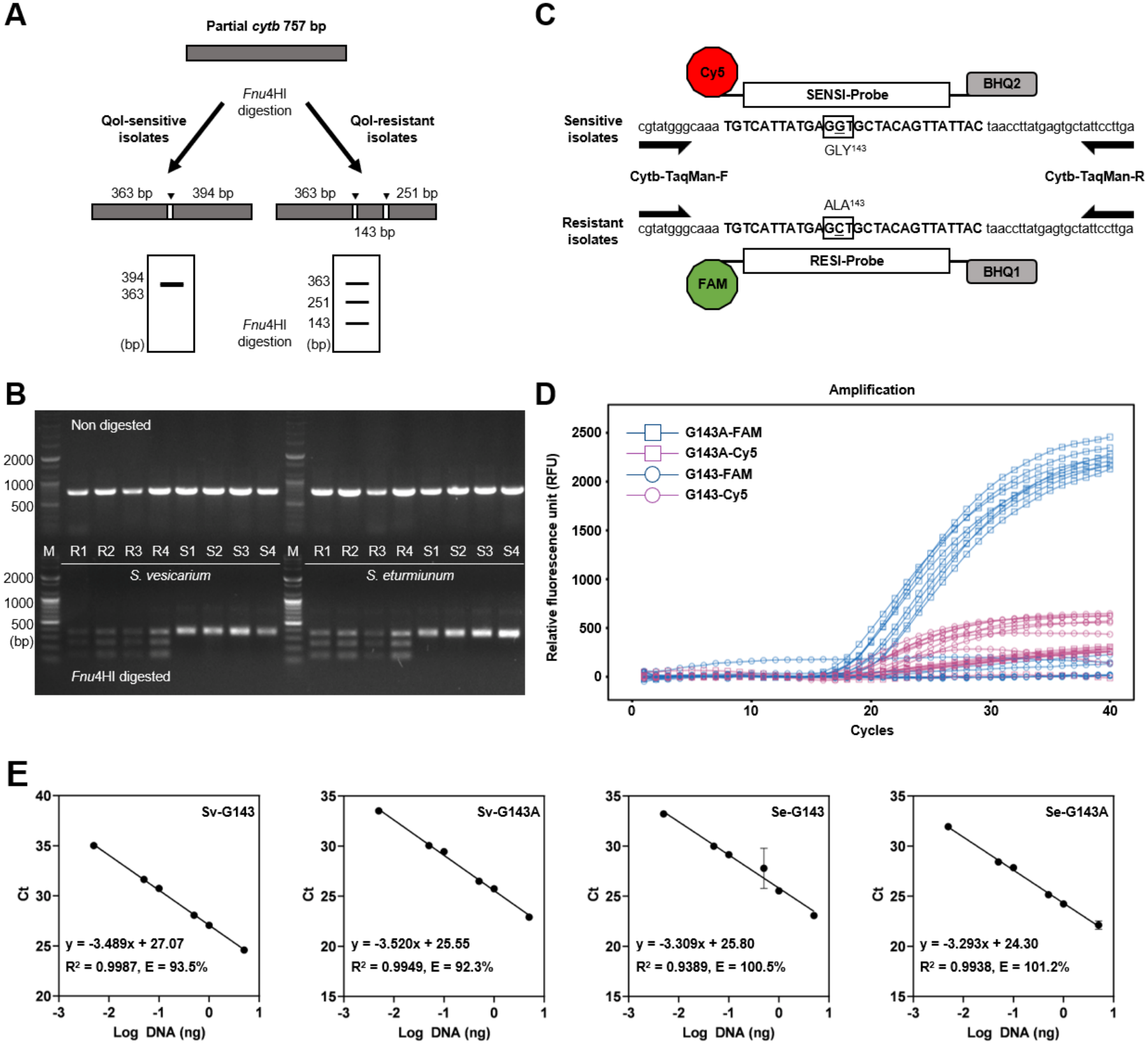
Detection of the G143A mutation in *S. eturmiunum* and *S. vesicarium* using CAPS and multiplex TaqMan assay. **(A)** Schematic diagram showing the restriction sites generated after *Fnu*4HI digestion of the amplified partial *cytb* gene. The left panel represents the partial *cytb* fragment amplified from sensitive isolates, whereas the right panel represents the fragment amplified from resistant isolates. In sensitive isolates, digestion produces two fragments of similar size, while in resistant isolates, three fragments are generated, each differing by approximately 100 bp. **(B)** CAPS assay results showing PCR fragments of the cytochrome b gene amplified with the Cytb-F/R from *S. eturmiunum* and *S. vesicarium* following electrophoresis (upper panel) and the corresponding fragments after digestion with *Fnu*4HI (lower panel). R1–R4 represent resistant isolates carrying the G143A mutation, whereas S1–S4 represent sensitive isolates lacking the mutation. M = marker. **(C)** Schematic diagram of the multiplex TaqMan assay used in this study, showing the *cytb* gene structure of QoI-sensitive and QoI-resistant isolates along with the binding sites of primers and probes. Probe sequences are presented in uppercase letters, and locked nucleic acid (LNA) residues are underlined. **(D)** Amplification curves showing allele-specific detection of sensitive (-○-) and resistant (-□-) genotypes using the multiplex TaqMan assay. **(E)** Panels represent Sv-G143, Sv-G143A, Se-G143, and Se-G143A genotypes. Standard curve showing the amplification (threshold cycle [Ct]) of the *cytb* gene at different DNA concentrations ranging from 0.005 to 5 ng. The linear regression equation, R² value, and amplification efficiency (E) are indicated in each graph.

The multiplex TaqMan assay distinguished the two alleles, G and A, at amino acid position 143 of the *cytb* gene (Fig. 6(C-D)). RESI-probe produced increased fluorescence only for isolates possessing the G143A mutation, whereas the SENSI-probe showed high RFU values in isolates lacking this mutation. However, low but detectable RFU signals were also observed in isolates carrying the mutation, likely due to mitochondrial DNA characteristics, suggesting that the isolates used in this study are more likely to be in a heteroplasmic rather than a homoplasmic state. In addition, the sensitivity of the multiplex TaqMan assay for each genotype was evaluated using DNA extracted from pure cultures at concentrations of 5, 1, 0.5, 0.1, 0.05, and 0.005 ng, followed by linear regression analysis. The assay distinguished the G143 and G143A genotypes across all tested DNA concentrations based on Ct values (Fig. 6(E)). The amplification efficiencies of the multiplex TaqMan assay were 93.5%, 92.3%, 100.5%, and 101.2% for Sv-G143, Sv-G143A, Se-G143, and Se-G143A, respectively. Collectively, these results show that CAPS and TaqMan assays targeting the G143A mutation clearly distinguish resistant isolates from sensitive isolates in *S. eturmiunum* and *S. vesicarium*.

## 4 DISCUSSION

SLB is a major foliar disease that adversely affects onion and garlic production worldwide. In this study, field surveys and pathogen identification were conducted in *Allium*-growing regions of the Republic of Korea between 2024 and 2025. Notably, *S. eturmiunum* was isolated exclusively from garlic, in contrast to previous reports in which this pathogen was associated with multiple hosts, including onion.^8,13–15,32^ To assess the potential host range of the two species, pathogenicity assays were performed on onion seedlings. The results demonstrated that *S. eturmiunum* readily infected onion and even caused more severe disease symptoms than *S. vesicarium*. These findings suggest that the restricted isolation of *S. eturmiunum* from garlic is unlikely to be explained by host specificity alone. Instead, other ecological factors, such as differences in fitness, survival, sporulation, or competition with *S. vesicarium* on onion, may limit its occurrence in onion fields.

Fungicide-amended plate assays revealed a wide range of EC_50_ values for pyraclostrobin in both species. Furthermore, pyraclostrobin resistance was associated with the presence of the G143A substitution in the mitochondrial *cytb* gene. This mutation has been reported in a wide range of fungal species, and the same mutation was consistently identified in isolates with high pyraclostrobin EC_50_ values.^3,33,34^ In the cross-resistance assay, similar patterns were observed between resistant and sensitive isolates across the five QoI fungicides tested, including pyraclostrobin. These results indicate that, consistent with previous studies, the G143A mutation is associated with cross-resistance to multiple QoI fungicides in *S. eturmiunum* and *S. vesicarium*.^34,35^

Notably, we successfully distinguished resistant and sensitive isolates of *S. eturmiunum* and *S. vesicarium* using CAPS and TaqMan assays targeting the G143A mutation. QoI fungicide resistance has long been shown to be associated with the G143A mutation in several previous studies.^3,5,27,33,35,36^ Since this mutation has been widely identified across diverse fungal species and is highly conserved, it was considered an appropriate target for the development of a diagnostic tool for resistance to this fungicide. However, previous studies on phytopathogenic fungi reported a QoI-resistant isolate exhibiting mitochondrial heteroplasmy, in which both QoI-sensitive and QoI-resistant alleles were present simultaneously.^37–39^ Mutations in mitochondrial DNA (mtDNA) are known to lead to phenotypic changes through the accumulation of mutant copies within mitochondria, creating a heteroplasmic state. In the isolates analyzed in this study, the low but detectable Cy5 fluorescence signal in G143A isolates may suggest mitochondrial heteroplasmy; however, direct quantification of mutant and wild-type mitochondrial allele ratios will be required to confirm this possibility. In addition, the assay successfully amplified DNA at concentrations as low as 5 pg, suggesting its potential utility for identifying *cytb* mutations in pathogens collected from SLB outbreak fields.

Based on our *in vivo* results, we speculate that the variable responses of G143A isolates to QoI fungicides may also be explained by the characteristics of mitochondrial inheritance. Although all resistant isolates carried the G143A mutation as confirmed by DNA sequencing, they exhibited considerable variation in disease severity and fungicide response on fungicide-treated onion seedlings. In contrast to typical target-site mutations in nuclear genes, which usually confer qualitative resistance, the G143A mutation is located in the multicopy mitochondrial genome. Consequently, the proportion of mutant and wild-type mitochondrial genomes may differ among isolates, resulting in different levels of functional resistance.^40^ This heteroplasmic nature may therefore cause the G143A mutation to behave more like a quantitative resistance mechanism than a typical qualitative resistance mutation, thereby producing variable disease development and fungicide responses even among isolates carrying the same mutation.

Previous studies have reported some cases of non-target-site resistance to QoI fungicides. In *Zymoseptoria tritici*, for example, enhanced efflux activity has been associated with increased resistance to several fungicides with different modes of action, including trifloxystrobin.^41^ Alternative respiration mediated by AOX has also been proposed as a potential mechanism contributing to QoI resistance. However, the lower ATP production efficiency of the AOX pathway, together with the potential susceptibility of AOX to plant-derived flavones, suggests that alternative respiration may have only a limited role in protecting pathogens from QoI fungicides under in planta conditions.^42,43^ Collectively, the broad range of disease control values observed among SLB isolates carrying the same *cytb* mutation may be attributable not only to the accumulation of mutations in the *cytb* gene but also to the combined effects of multiple factors.

## ACKNOWLEDGEMENTS

This work was carried out with the support of "Cooperative Research Program for Agriculture Science & Technology Development (No. RS-2024-00399621)" Rural Development Administration, Republic of Korea, and the Korea Research Institute of Chemical Technology (KRICT) intramural funding (KK2632-20). The authors have no conflicts of interest to declare.

## DATA AVAILABILITY

All data supporting the findings of this study are available within the paper and its supplementary data.

## REFERENCES

1 Bartlett DW, Clough JM, Godwin JR, Hall AA, Hamer M and Parr-Dobrzanski B, The strobilurin fungicides. Pest Manag. Sci. 58: 649–662 (2002).

2 Fernández-Ortuño D, Torés JA, De Vicente A and Pérez-García A, Mechanisms of resistance to QoI fungicides in phytopathogenic fungi. Int. Microbiol. 11: 1–9 (2008).

3 Lesniak KE, Proffer TJ, Beckerman JL and Sundin GW, Occurrence of QoI resistance and detection of the G143A mutation in Michigan populations of *Venturia inaequalis*. Plant Dis. 95: 927–934 (2011).

4 Waard MA, Georgopoulos SG, Hollomon DW, Ishii H, Leroux P, Ragsdale NN and Schwinn FJ, Chemical control of plant diseases: problems and prospects. Annu. Rev. Phytopathol. 31: 403–421 (1993).

5 Kim Y-S, Dixon EW, Vincelli P and Farman ML, Field resistance to strobilurin (QoI) fungicides in *Pyricularia grisea* caused by mutations in the mitochondrial cytochrome *b* gene. Phytopathology 93: 891–900 (2003).

6 Sierotzki H, Parisi S, Steinfeld U, Tenzer I, Poirey S and Gisi U, Mode of resistance to respiration inhibitors at the cytochrome bc1 enzyme complex of *Mycosphaerella fijiensis* field isolates. Pest Manag. Sci. 56: 833–841 (2000).

7 Sierotzki H, Wullschleger J and Gisi U, Point mutation in cytochrome *b* gene conferring resistance to strobilurin fungicides in *Erysiphe graminis* f. sp. *tritici* field isolates. Pestic. Biochem. Physiol. 68: 107–112 (2000).

8 Dedecan O, Güneş N, Talapov T, Sarpkaya K, Yüceer S and Can C, First report of *Stemphylium eturmiunum* from garlic (*Allium sativum* L.) growing areas of Türkiye. Crop Prot. 195: 107253 (2025).

9 Dumin W, Park M-J, Han Y-K, Bae Y-S, Park J-H and Back C-G, First report of leaf spot disease caused by *Stemphylium eturmiunum* on garlic in Korea. Plant Dis. 106: 318 (2022).

10 Wang C-H, Tsai Y-C, Tsai I, Chung C-L, Lin Y-C, Hung T-H, Suwannarach N, Cheewangkoon R, Elgorban AM and Ariyawansa HA, Stemphylium leaf blight of Welsh onion (*Allium fistulosum*): an emerging disease in Sanxing, Taiwan. Plant Dis. 105: 4121–4131 (2021).

11 Köhl J, Groenenboom-de Haas B, Goossen-van de Geijn H, Speksnijder A, Kastelein P, de Hoog S and Gerrits van den Ende B, Pathogenicity of *Stemphylium vesicarium* from different hosts causing brown spot in pear. Eur. J. Plant Pathol. 124: 151–162 (2009).

12 Stricker S. Improving integrated pest management of Stemphylium leaf blight of onion. University of Guelph (2021).

13 Spadoni A, Ippolito A and Sanzani SM, First report of *Stemphylium eturmiunum* causing postharvest rot of sweet cherry in Italy. Crop Prot. 132: 105112 (2020).

14 Stratford E and Banniza S, First report of *Stemphylium eturmiunum* causing Stemphylium blight on *Vicia faba* in Canada. Can. J. Plant Pathol. 46: 580–584 (2024).

15 Cong Z, Xinlong P, Kong BH, Yueqiu H, Jun M, Yongcui M and Keqiang C, First report of *Stemphylium eturmiunum* causing leaf spot and black spot on apple in Zhaotong, Yunnan, China. Plant Dis. 106: 1988 (2022).

16 Basallote-Ureba MJ, Prados-Ligero AM and Melero-Vara JM, Aetiology of leaf spot of garlic and onion caused by *Stemphylium vesicarium* in Spain. Plant Pathol. 48: 139–145 (1999).

17 Hay F, Stricker S, Gossen BD, McDonald MR, Heck D, Hoepting C, Sharma S and Pethybridge S, Stemphylium leaf blight: a re-emerging threat to onion production in Eastern North America. Plant Dis. 105: 3780–3794 (2021).

18 Shemesh-Mayer E and Kamenetsky-Goldstein R. Traditional and novel approaches in garlic (Allium sativum L.) breeding. In Advances in Plant Breeding Strategies: Vegetable Crops: Volume 8: Bulbs, Roots and Tubers, Al-Khayri, J. M., Jain, S. M., Johnson, D. V. Eds.; Springer International Publishing, 2021; pp 3–49.

19 Alberoni G, Collina M, Lanen C, Leroux P and Brunelli A, Field strains of *Stemphylium vesicarium* with a resistance to dicarboximide fungicides correlated with changes in a two-component histidine kinase. Eur. J. Plant Pathol. 128: 171–184 (2010).

20 Alberoni G, Cavallini D, Collina M and Brunelli A, Characterisation of the first *Stemphylium vesicarium* isolates resistant to strobilurins in Italian pear orchards. Eur. J. Plant Pathol. 126: 453–457 (2010).

21 Chen W-c, Wei L-l, Zheng H-h, Zhang P-c, Wang B-r, Zhao W-c, Lou T-c, Wang J, Liu X-l, Deng S et al., Biological characteristics and molecular mechanism of procymidone resistance in *Stemphylium eturmiunum* from garlic. Plant Dis. 105: 1951–1959 (2021).

22 Chi M-H, Park S-Y and Lee Y-H, A quick and safe method for fungal DNA extraction. Plant Pathol. J. 25: 108–111 (2009).

23 Kumar S, Stecher G, Suleski M, Sanderford M, Sharma S and Tamura K, MEGA12: molecular evolutionary genetic analysis version 12 for adaptive and green computing. Mol. Biol. Evol. 41: 12 (2024).

24 Edler D, Klein J, Antonelli A and Silvestro D, raxmlGUI 2.0: A graphical interface and toolkit for phylogenetic analyses using RAxML. Methods Ecol. Evol. 12: 373–377 (2021).

25 Lee JJ, Kim H, Kim J-C and Choi GJ, A bioassay for testing garlic resistance to leaf blight caused by *Stemphylium vesicarium*. *Hortic*. Sci. Technol. 40: 324–337 (2022).

26 Hay F, Heck DW, Klein A, Sharma S, Hoepting C and Pethybridge SJ, Spatiotemporal dynamics of Stemphylium leaf blight and potential inoculum sources in New York onion fields. Plant Dis. 106: 1381–1391 (2022).

27 Samuel S, Papayiannis LC, Leroch M, Veloukas T, Hahn M and Karaoglanidis GS, Evaluation of the incidence of the G143A mutation and *cytb* intron presence in the cytochrome bc-1 gene conferring QoI resistance in *Botrytis cinerea* populations from several hosts. Pest Manag. Sci. 67: 1029–1036 (2011).

28 Leroux P, Gredt M, Leroch M and Walker A-S, Exploring mechanisms of resistance to respiratory inhibitors in field strains of *Botrytis cinerea*, the causal agent of gray mold. Appl. Environ. Microbiol. 76: 6615–6630 (2010).

29 Puig M, Ruz L, Montesinos E, Moragrega C and Llorente I, Combined morphological and molecular approach for identification of *Stemphylium vesicarium* inoculum in pear orchards. Fungal Biol. 119: 136–144 (2015).

30 Woudenberg JHC, Hanse B, van Leeuwen GCM, Groenewald JZ and Crous PW, Stemphylium revisited. Stud. Mycol. 87: 77–103 (2017).

31 Stricker SM, Tayviah CS, Gossen BD and McDonald MR, Fungicide efficacy and timing for the management of *Stemphylium vesicarium* on onion. Can. J. Plant Pathol. 43: 275–287 (2021).

32 Fernández J and Riveravargas LI, Leaf blight of onion caused by *Pleospora eturmiuna* Simm.(teleomorph of *Stemphylium eturmiunum*) in Puerto Rico. J. Agric. Univ. PR 92: 235–239 (2008).

33 Fontaine S, Remuson F, Fraissinet-Tachet L, Micoud A, Marmeisse R and Melayah D, Monitoring of *Venturia inaequalis* harbouring the QoI resistance G143A mutation in French orchards as revealed by PCR assays. Pest Manag. Sci. 65: 74–81 (2009).

34 Bolton MD, Rivera V and Secor G, Identification of the G143A mutation associated with QoI resistance in *Cercospora beticola* field isolates from Michigan, United States. Pest Manag. Sci. 69: 35–39 (2013).

35 Li T, Xu J, Gao H, Cao Z, Wang J, Cai Y, Duan Y and Zhou M, The G143A/S substitution of mitochondrially encoded cytochrome *b* (*cytb*) in *Magnaporthe oryzae* confers resistance to quinone outside inhibitors. Pest Manag. Sci. 78: 4850–4858 (2022).

36 Köller W, Parker DM, Turechek WW, Avila-Adame C and Cronshaw K, A two-phase resistance response of *Venturia inaequalis* populations to the QoI fungicides kresoxim-methyl and trifloxystrobin. Plant Dis. 88: 537–544 (2004).

37 Ishii H, Fountaine J, Chung W-H, Kansako M, Nishimura K, Takahashi K and Oshima M, Characterisation of QoI-resistant field isolates of *Botrytis cinerea* from citrus and strawberry. Pest Manag. Sci. 65: 916–922 (2009).

38 Vielba-Fernández A, Bellón-Gómez D, Torés JA, de Vicente A, Pérez-García A and Fernández-Ortuño D, Heteroplasmy for the cytochrome *b* gene in *Podosphaera xanthii* and its role in resistance to QoI fungicides in Spain. Plant Dis. 102: 1599–1605 (2018).

39 Lesemann SS, Schimpke S, Dunemann F and Deising HB, Mitochondrial heteroplasmy for the cytochrome *b* gene controls the level of strobilurin resistance in the apple powdery mildew fungus *Podosphaera leucotricha* (Ell. & Ev.) E.S. Salmon. J. Plant Dis. Prot. 113: 259–266 (2006).

40 Villani SM and Cox KD, Heteroplasmy of the cytochrome *b* gene in *Venturia inaequalis* and Its involvement in quantitative and practical resistance to trifloxystrobin. Phytopathology 104: 945–953 (2014).

41 Omrane S, Sghyer H, Audéon C, Lanen C, Duplaix C, Walker A-S and Fillinger S, Fungicide efflux and the MgMFS1 transporter contribute to the multidrug resistance phenotype in *Zymoseptoria tritici* field isolates. Environ. Microbiol. 17: 2805–2823 (2015).

42 Hawkins NJ and Fraaije BA, Fitness penalties in the evolution of fungicide resistance. Annu. Rev. Phytopathol. 56: 339–360 (2018).

43 Wood PM and Hollomon DW, A critical evaluation of the role of alternative oxidase in the performance of strobilurin and related fungicides acting at the Qo site of Complex III. Pest Manag. Sci. 59: 499–511 (2003).

