## Supporting information for "Emergence of G143A-associated QoI resistance in Stemphylium leaf blight pathogens of *Allium* crops"

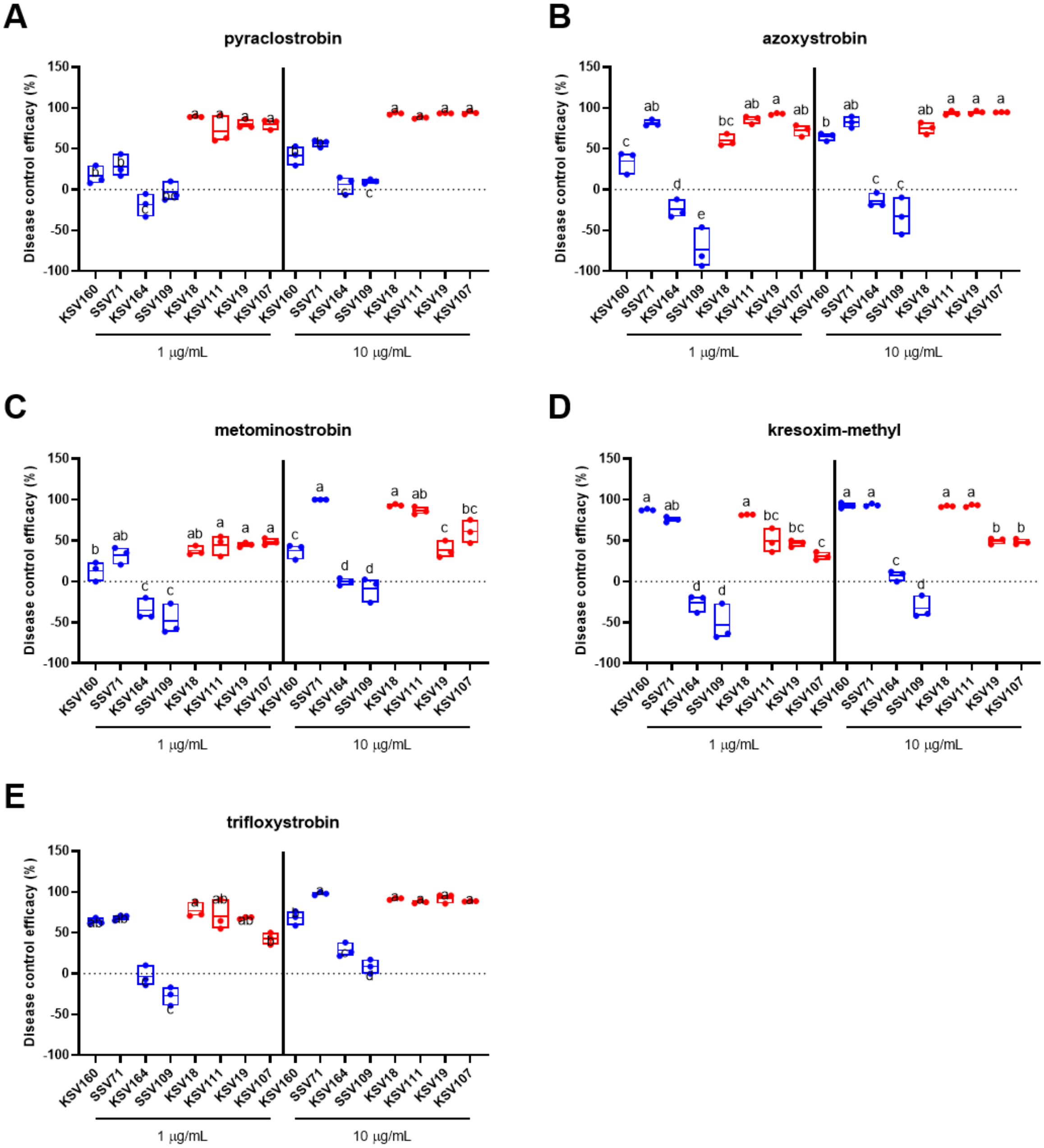

A
pyraclostrobin
Disease control efficacy (%)
150 100 50 0 -50 -100
b b c bc a a a a
b b c c a a a a
KSV160 SSV71 KSV164 SSV109 KSV18 KSV111 KSV19 KSV107
KSV160 SSV71 KSV164 SSV109 KSV18 KSV111 KSV19 KSV107
1 μg/mL
10 μg/mL
B
azoxystrobin
Disease control efficacy (%)
150 100 50 0 -50 -100
c ab d e bc ab a ab
b ab c c ab a a a
KSV160 SSV71 KSV164 SSV109 KSV18 KSV111 KSV19 KSV107
KSV160 SSV71 KSV164 SSV109 KSV18 KSV111 KSV19 KSV107
1 μg/mL
10 μg/mL
C
metominostrobin
Disease control efficacy (%)
150 100 50 0 -50 -100
b ab c c ab a a a
c a d d a ab c bc
KSV160 SSV71 KSV164 SSV109 KSV18 KSV111 KSV19 KSV107
KSV160 SSV71 KSV164 SSV109 KSV18 KSV111 KSV19 KSV107
1 μg/mL
10 μg/mL
D
kresoxim-methyl
Disease control efficacy (%)
150 100 50 0 -50 -100
a ab d d a bc bc c
a a c d a a b b
KSV160 SSV71 KSV164 SSV109 KSV18 KSV111 KSV19 KSV107
KSV160 SSV71 KSV164 SSV109 KSV18 KSV111 KSV19 KSV107
1 μg/mL
10 μg/mL
E
trifloxystrobin
Disease control efficacy (%)
150 100 50 0 -50 -100
ab ab c c a ab ab b
b a c d a a a a
KSV160 SSV71 KSV164 SSV109 KSV18 KSV111 KSV19 KSV107
KSV160 SSV71 KSV164 SSV109 KSV18 KSV111 KSV19 KSV107
1 μg/mL
10 μg/mL


1

**Figure S1. Efficacy of QoI fungicides against G143 and G143A isolates on onion seedlings.**

**(A-E)** Box plots showing the control values of G143A and G143 isolates. Disease control values were calculated by comparing disease severity on plants treated with 1% DMSO (control) and QoI fungicides [**(A)** pyraclostrobin, **(B)** azoxystrobin, **(C)** metominostrobin, **(D)** kresoxim-methyl, and **(E)** trifloxystrobin] at concentrations of 1 and 10 μg/mL following inoculation with the same isolate. Negative disease control values indicate that disease severity was greater on fungicide-treated plants than on control plants. Different letters indicate significant differences among isolates based on one-way ANOVA followed by Tukey's HSD post-hoc test ($P < 0.05$).

**Table S1. Information of collected isolates from SLB of *Allium* crops in the Republic of Korea.**

| Isolate number | Species[a] | Host | Province | Coordinate (°N, °E) | Year collected |
| --- | --- | --- | --- | --- | --- |
| KSV2 | Se | Garlic | South Jeolla | 35.0214119096333, 126.411936248244 | 2024 |
| KSV3 | Se | Garlic | South Jeolla | 35.0214119096333, 126.411936248244 | 2024 |
| KSV4 | Se | Garlic | South Jeolla | 35.0214119096333, 126.411936248244 | 2024 |
| KSV5 | Se | Garlic | North Gyeongsang | 36.568460763249, 128.729587379397 | 2024 |
| KSV6 | Se | Garlic | North Gyeongsang | 36.568460763249, 128.729587379397 | 2024 |
| KSV7 | Se | Garlic | North Gyeongsang | 36.568460763249, 128.729587379397 | 2024 |
| KSV8 | Se | Garlic | North Gyeongsang | 36.568460763249, 128.729587379397 | 2024 |
| KSV9 | Se | Garlic | North Chungcheong | 36.9846577435687, 128.365546464353 | 2024 |
| KSV10 | Se | Garlic | North Chungcheong | 36.9846577435687, 128.365546464353 | 2024 |
| KSV11 | Se | Garlic | North Chungcheong | 36.9846577435687, 128.365546464353 | 2024 |
| KSV12 | Se | Garlic | North Chungcheong | 36.9846577435687, 128.365546464353 | 2024 |
| KSV14 | Se | Garlic | South Chungcheong | 36.74560468436, 126.297926066959 | 2024 |
| KSV16 | Se | Garlic | North Chungcheong | 36.3276591346512, 127.759857209786 | 2024 |
| KSV17 | Se | Garlic | North Chungcheong | 36.3276591346512, 127.759857209786 | 2024 |
| KSV18 | Sv | Garlic | South Jeolla | 35.010344515659, 126.51592214965 | 2024 |
| KSV19 | Se | Garlic | South Jeolla | 35.3204168100539, 126.981845552341 | 2024 |
| KSV20 | Se | Garlic | South Jeolla | 35.3204168100539, 126.981845552341 | 2024 |
| KSV22 | Sv | Onion | North Jeolla | 35.7155448409916, 126.66200939153 | 2024 |
| KSV23 | Sv | Onion | North Jeolla | 35.7155448409916, 126.66200939153 | 2024 |
| KSV24 | Sv | Onion | South Jeolla | 34.8231113964846, 126.441602770842 | 2024 |
| KSV27 | Sv | Onion | South Jeolla | 34.8231113964846, 126.441602770842 | 2024 |
| KSV29 | Sv | Onion | South Jeolla | 34.8231113964846, 126.441602770842 | 2024 |
| KSV30 | Sv | Onion | South Jeolla | 34.8231113964846, 126.441602770842 | 2024 |

| | | | | | |
|---|---|---|---|---|---|
| KSV31 | Sv | Onion | South Jeolla | 34.8231113964846, 126.441602770842 | 2024 |
| KSV32 | Sv | Onion | South Jeolla | 34.8231113964846, 126.441602770842 | 2024 |
| KSV42 | Sv | Onion | South Jeolla | 34.5125150991012, 126.291991132984 | 2024 |
| KSV43 | Sv | Onion | South Jeolla | 34.5125150991012, 126.291991132984 | 2024 |
| KSV44 | Sv | Onion | South Jeolla | 34.5125150991012, 126.291991132984 | 2024 |
| KSV47 | Se | Garlic | South Jeolla | 34.9905663839512, 126.476340860131 | 2024 |
| KSV48 | Se | Garlic | South Jeolla | 34.9905663839512, 126.476340860131 | 2024 |
| KSV49 | Se | Garlic | South Jeolla | 34.9905663839512, 126.476340860131 | 2024 |
| KSV51 | Se | Garlic | South Jeolla | 34.9307039683447, 126.50201751663 | 2024 |
| KSV52 | Se | Garlic | South Jeolla | 34.9307039683447, 126.50201751663 | 2024 |
| KSV53 | Se | Garlic | South Jeolla | 34.9307039683447, 126.50201751663 | 2024 |
| KSV54 | Se | Garlic | North Chungcheong | 37.1023344087686, 128.358801243342 | 2024 |
| KSV56 | Se | Garlic | North Chungcheong | 37.1023344087686, 128.358801243342 | 2024 |
| KSV57 | Se | Garlic | North Chungcheong | 37.1023344087686, 128.358801243342 | 2024 |
| KSV62 | Sv | Garlic | North Gyeongsang | 36.0203659119493, 128.852296715169 | 2024 |
| KSV65 | Se | Garlic | North Gyeongsang | 36.3007525533014, 128.576348899729 | 2024 |
| KSV66 | Se | Garlic | North Gyeongsang | 36.3007525533014, 128.576348899729 | 2024 |
| KSV67 | Sv | Onion | North Gyeongsang | 36.2549801744472, 128.475262006979 | 2024 |
| KSV69 | Se | Garlic | North Gyeongsang | 36.2995500795302, 128.330803755017 | 2024 |
| KSV72 | Sv | Onion | South Jeolla | 34.5971082183862, 126.314052563406 | 2024 |
| KSV76 | Se | Garlic | North Gyeongsang | 36.3559132632107, 128.694803424583 | 2024 |
| KSV77 | Se | Garlic | North Gyeongsang | 36.3559132632107, 128.694803424583 | 2024 |
| KSV78 | Se | Garlic | North Gyeongsang | 36.3559132632107, 128.694803424583 | 2024 |
| KSV79 | Se | Garlic | North Gyeongsang | 36.3007525533014, 128.576348899729 | 2024 |
| KSV80 | Se | Garlic | North Gyeongsang | 36.3007525533014, 128.576348899729 | 2024 |

| | | | | | |
|---|---|---|---|---|---|
| KSV81 | Se | Garlic | North Gyeongsang | 36.3007525533014, 128.576348899729 | 2024 |
| KSV82 | Se | Garlic | South Chungcheong | 36.6052117759079, 126.550065995037 | 2024 |
| KSV86 | Se | Garlic | North Chungcheong | 36.4947951319883, 127.596565256625 | 2024 |
| KSV87 | Se | Garlic | North Chungcheong | 36.4947951319883, 127.596565256625 | 2024 |
| KSV88 | Se | Garlic | North Chungcheong | 36.4947951319883, 127.596565256625 | 2024 |
| KSV89 | Se | Garlic | North Chungcheong | 36.4947951319883, 127.596565256625 | 2024 |
| KSV90 | Se | Garlic | North Chungcheong | 36.4947951319883, 127.596565256625 | 2024 |
| KSV91 | Se | Garlic | North Chungcheong | 36.6346495436601, 127.488478654752 | 2024 |
| KSV92 | Se | Garlic | North Chungcheong | 36.6346495436601, 127.488478654752 | 2024 |
| KSV93 | Se | Garlic | North Chungcheong | 36.6346495436601, 127.488478654752 | 2024 |
| KSV94 | Se | Garlic | North Chungcheong | 36.6346495436601, 127.488478654752 | 2024 |
| KSV97 | Se | Garlic | North Chungcheong | 37.0284149192896, 128.38539776772 | 2024 |
| KSV99 | Se | Garlic | North Chungcheong | 37.1023344087686, 128.358801243342 | 2024 |
| KSV100 | Se | Garlic | North Chungcheong | 37.1023344087686, 128.358801243342 | 2024 |
| KSV101 | Se | Garlic | North Chungcheong | 36.9865888752015, 128.368105855161 | 2024 |
| KSV104 | Sv | Garlic | North Jeolla | 35.7155448409916, 126.66200939153 | 2024 |
| KSV106 | Se | Garlic | North Jeolla | 35.7767645592007, 127.01220123032 | 2024 |
| KSV107 | Se | Garlic | North Jeolla | 35.7767645592007, 127.01220123032 | 2024 |
| KSV108 | Se | Garlic | North Jeolla | 35.6606460494288, 127.160440115153 | 2024 |
| KSV109 | Se | Garlic | North Jeolla | 35.6606460494288, 127.160440115153 | 2024 |
| KSV110 | Se | Garlic | North Jeolla | 35.6606460494288, 127.160440115153 | 2024 |
| KSV111 | Sv | Garlic | South Chungcheong | 36.3524214833306, 126.952210775458 | 2025 |
| KSV117 | Sv | Garlic | South Chungcheong | 36.2036143159241, 127.03359451631 | 2025 |
| KSV118 | Sv | Garlic | South Chungcheong | 36.2036143159241, 127.03359451631 | 2025 |
| KSV120 | Sv | Garlic | South Chungcheong | 36.1581139641803, 127.01795887547 | 2025 |

| | | | | | |
|---|---|---|---|---|---|
| KSV122 | Sv | Garlic | South Chungcheong | 36.1735383653387, 127.062770561715 | 2025 |
| KSV123 | Se | Garlic | North Jeolla | 35.7029307202134, 127.577738704681 | 2025 |
| KSV125 | Se | Garlic | North Jeolla | 35.7319368232819, 127.58891316457 | 2025 |
| KSV127 | Se | Garlic | North Jeolla | 35.7319368232819, 127.58891316457 | 2025 |
| KSV128 | Se | Garlic | North Jeolla | 35.7319368232819, 127.58891316457 | 2025 |
| KSV129 | Se | Garlic | North Jeolla | 35.7319368232819, 127.58891316457 | 2025 |
| KSV130 | Se | Garlic | North Jeolla | 35.7319368232819, 127.58891316457 | 2025 |
| KSV131 | Se | Garlic | North Jeolla | 35.7855804602884, 127.612536467041 | 2025 |
| KSV132 | Se | Garlic | North Jeolla | 35.7855804602884, 127.612536467041 | 2025 |
| KSV133 | Se | Garlic | North Jeolla | 35.7855804602884, 127.612536467041 | 2025 |
| KSV134 | Se | Garlic | North Jeolla | 35.7855804602884, 127.612536467041 | 2025 |
| KSV135 | Se | Garlic | North Jeolla | 35.7855804602884, 127.612536467041 | 2025 |
| KSV136 | Se | Garlic | North Jeolla | 35.8635049251987, 127.653046687405 | 2025 |
| KSV139 | Se | Garlic | North Jeolla | 35.9455181920728, 127.659390970009 | 2025 |
| KSV140 | Se | Garlic | North Jeolla | 35.9455181920728, 127.659390970009 | 2025 |
| KSV141 | Se | Garlic | South Chungcheong | 36.1308143366999, 127.453747428935 | 2025 |
| KSV142 | Se | Garlic | South Chungcheong | 36.1308143366999, 127.453747428935 | 2025 |
| KSV145 | Se | Garlic | South Chungcheong | 36.194893351027, 127.476010924681 | 2025 |
| KSV146 | Se | Garlic | South Chungcheong | 36.194893351027, 127.476010924681 | 2025 |
| KSV148 | Se | Garlic | South Chungcheong | 36.1251549263367, 127.098985768452 | 2025 |
| KSV149 | Se | Garlic | South Chungcheong | 36.1251549263367, 127.098985768452 | 2025 |
| KSV150 | Sv | Garlic | North Jeolla | 35.829403251891, 127.134288790967 | 2025 |
| KSV151 | Se | Garlic | North Jeolla | 35.8122369480265, 127.119796025933 | 2025 |
| KSV152 | Se | Garlic | North Jeolla | 35.7717563155276, 127.206960976262 | 2025 |
| KSV153 | Sv | Garlic | North Jeolla | 35.6737946086992, 127.27080317392 | 2025 |

| | | | | | |
|---|---|---|---|---|---|
| KSV154 | Se | Garlic | North Jeolla | 35.6737946086992, 127.27080317392 | 2025 |
| KSV155 | Se | Garlic | North Jeolla | 35.6737946086992, 127.27080317392 | 2025 |
| KSV156 | Sv | Garlic | North Jeolla | 35.6298865194596, 127.333125544753 | 2025 |
| KSV157 | Se | Garlic | North Jeolla | 35.4180734503834, 127.384212354963 | 2025 |
| KSV158 | Sv | Garlic | North Jeolla | 35.4180734503834, 127.384212354963 | 2025 |
| KSV159 | Sv | Garlic | South Gyeongsang | 34.8309939303435, 128.000998046173 | 2025 |
| KSV160 | Sv | Garlic | South Gyeongsang | 34.8309939303435, 128.000998046173 | 2025 |
| KSV162 | Sv | Garlic | North Gyeongsang | 36.4220810970612, 128.674272170914 | 2025 |
| KSV163 | Se | Garlic | North Gyeongsang | 36.3559132632107, 128.694803424583 | 2025 |
| KSV164 | Se | Garlic | North Gyeongsang | 36.3559132632107, 128.694803424583 | 2025 |
| KSV165 | Se | Garlic | North Gyeongsang | 36.3559132632107, 128.694803424583 | 2025 |
| KSV166 | Se | Garlic | North Gyeongsang | 36.4752869602867, 128.65952881444 | 2025 |
| KSV167 | Se | Garlic | North Gyeongsang | 36.4752869602867, 128.65952881444 | 2025 |
| KSV170 | Se | Garlic | North Gyeongsang | 36.63543056145, 128.390085456074 | 2025 |
| KSV171 | Se | Garlic | North Gyeongsang | 36.608650802639, 128.277405203635 | 2025 |
| KSV172 | Se | Garlic | North Gyeongsang | 36.5794513514713, 128.145579813461 | 2025 |
| KSV173 | Se | Garlic | North Gyeongsang | 36.5794513514713, 128.145579813461 | 2025 |
| KSV174 | Se | Garlic | North Gyeongsang | 36.5794513514713, 128.145579813461 | 2025 |
| KSV175 | Se | Garlic | North Gyeongsang | 36.5794513514713, 128.145579813461 | 2025 |
| KSV176 | Se | Garlic | North Gyeongsang | 36.5794513514713, 128.145579813461 | 2025 |
| SSV5 | Sv | Garlic | Gyeonggi | 37.304556986101, 127.489516250258 | 2024 |
| SSV12 | Sv | Onion | Gyeonggi | 37.090466524742, 127.476874615174 | 2024 |
| SSV21 | Sv | Garlic | Gyeonggi | 37.0785624890218, 127.422482028551 | 2024 |
| SSV29 | Sv | Onion | Gyeonggi | 37.0785624890218, 127.422482028551 | 2024 |
| SSV30 | Sv | Onion | Gyeonggi | 37.0785624890218, 127.422482028551 | 2024 |

| | | | | | |
|---|---|---|---|---|---|
| SSV32 | Sv | Onion | Gyeonggi | 37.0730098580051, 127.374843682254 | 2024 |
| SSV33 | Sv | Garlic | Gyeonggi | 37.023044934813, 127.290894272217 | 2024 |
| SSV34 | Sv | Garlic | Gyeonggi | 37.023044934813, 127.290894272217 | 2024 |
| SSV37 | Sv | Garlic | Gyeonggi | 37.1142114270497, 127.287957270843 | 2024 |
| SSV38 | Sv | Garlic | Gyeonggi | 37.1142114270497, 127.287957270843 | 2024 |
| SSV39 | Sv | Onion | Gyeonggi | 37.1142114270497, 127.287957270843 | 2024 |
| SSV40 | Sv | Onion | Gyeonggi | 37.1142114270497, 127.287957270843 | 2024 |
| SSV41 | Se | Garlic | Gyeonggi | 37.2489295288459, 127.357967852826 | 2025 |
| SSV44 | Sv | Garlic | Gyeonggi | 37.2489295288459, 127.357967852826 | 2025 |
| SSV62 | Se | Garlic | Gyeonggi | 37.253195360227, 127.455927234167 | 2025 |
| SSV65 | Se | Garlic | Gyeonggi | 37.253195360227, 127.455927234167 | 2025 |
| SSV66 | Sv | Garlic | Gyeonggi | 37.0826914685267, 127.2634642949 | 2025 |
| SSV71 | Sv | Garlic | Gyeonggi | 37.0826914685267, 127.2634642949 | 2025 |
| SSV78 | Se | Garlic | Gyeonggi | 37.0826914685267, 127.2634642949 | 2025 |
| SSV79 | Se | Garlic | Gyeonggi | 37.0826914685267, 127.2634642949 | 2025 |
| SSV83 | Se | Garlic | Gyeonggi | 37.0826914685267, 127.2634642949 | 2025 |
| SSV85 | Se | Garlic | Gyeonggi | 37.2343060386834, 127.201357139725 | 2025 |
| SSV86 | Se | Garlic | Gyeonggi | 37.2343060386834, 127.201357139725 | 2025 |
| SSV92 | Sv | Garlic | Gyeonggi | 37.2343060386834, 127.201357139725 | 2025 |
| SSV93 | Sv | Garlic | Gyeonggi | 37.2343060386834, 127.201357139725 | 2025 |
| SSV94 | Se | Garlic | Gyeonggi | 37.1001416853059, 127.090848944811 | 2025 |
| SSV101 | Se | Garlic | Gyeonggi | 37.1001416853059, 127.090848944811 | 2025 |
| SSV102 | Se | Garlic | Gyeonggi | 37.1001416853059, 127.090848944811 | 2025 |
| SSV104 | Se | Garlic | Gyeonggi | 37.1319117255677, 127.042080778441 | 2025 |
| SSV105 | Se | Garlic | Gyeonggi | 37.1319117255677, 127.042080778441 | 2025 |

| | | | | | |
|---|---|---|---|---|---|
| SSV107 | Se | Garlic | Gyeonggi | 37.1319117255677, 127.042080778441 | 2025 |
| SSV108 | Se | Garlic | Gyeonggi | 37.1319117255677, 127.042080778441 | 2025 |
| SSV109 | Se | Garlic | Gyeonggi | 37.1319117255677, 127.042080778441 | 2025 |
| SSV128 | Sv | Welsh onion | Gyeonggi | 37.2343060386834, 127.201357139725 | 2025 |
| SSV156 | Sv | Onion | Gyeonggi | 37.1001416853059, 127.090848944811 | 2025 |
| SSV158 | Sv | Onion | Gyeonggi | 37.1001416853059, 127.090848944811 | 2025 |
| SSV166 | Sv | Onion | Gyeonggi | 37.253195360227, 127.455927234167 | 2025 |
| SSV170 | Sv | Onion | Gyeonggi | 37.253195360227, 127.455927234167 | 2025 |

[a] Se and Sv represent *S. eturmiunum* and *S. vesicarium*, respectively.

**Table S2. Primers and probes used in this study.**

| Primer name | Primer sequence (5'-3') | Application |
| --- | --- | --- |
| ITS5 | GGAAGTAAAAGTCGTAACAAGG | Amplify internal transcribed spacer (ITS) |
| ITS4 | TCCTCCGCTTATTGATATGC | |
| gpd1 | CAACGGCTTCGGTCGCATTG | Amplify glyceraldehyde-3-phosphate dehydrogenase (*gpd*) |
| gpd2 | GCCAAGCAGTTGGTTGTGC | |
| Cytb-F | CCATTAGGAGAGCATTACAGACAG | Amplify the partial Sv-/Se-*cytb* genes fragment for sequencing |
| Cytb-R | GATTGATAGACGGAGACGGTTACA | |
| Cytb-TAQ-F | AATAAGTAAGTTTGTATGTTCTTC | Primer for multiplex TaqMan real-time PCR |
| Cytb-TAQ-R | CTCAACAATATCTTGTCCTAC | |
| RESI-probe | FAM[a]-TGTCATTATGAGC[b]TGCTACAGTTATTAC-BHQ1[c] | TaqMan probe for A143 allele |
| SENSI-probe | Cy5-TGTCATTATGAGG[b]TGCTACAGTTATTAC-BHQ2[c] | TaqMan probe for G143 allele |

[a] FAM (carboxyfluorescein) and Cy5 (cyanine 5) at the 5' end represent the fluorescent dyes.

[b] The underlined letters indicate the mutation base and locked nucleic acid (LNA).

[c] BHQ1 (black hole quencher 1) and BHQ2 (black hole quencher 2) at the 3' end represent the nonfluorescent quenchers.
